# OR-GSEA: Curated family-level gene sets for human olfactory receptors

**DOI:** 10.64898/2026.12.08.772166

**Authors:** Jakub Šofranko, Natalia Hunarova, Martin Kolisek

## Abstract

Olfactory receptors (ORs) represent the largest G-protein-coupled receptor family in humans, with growing relevance in ectopic tissue physiology and disease. ORs are divided into 18 families, where individual family could play different role in evolution, development or its expression could change during diseases. Existing gene sets, such as the KEGG Olfactory transduction pathway (hsa04740) and the Reactome Olfactory Signaling Pathway (R-HSA-381753), group most OR genes into a single pathway, masking potential family-level differences in expression or function. To address this, we constructed Gene Set Enrichment Analysis compatible gene sets for human ORs categorized into 18 families based on HORDE database. An openly available, re-runnable pipeline further allows users to regenerate updated gene sets as annotations evolve. Three filtering levels of ORs were established to deal with the pseudogenes, leading to three different ready to use .*gmt* files. We demonstrated its technical plausibility and functionality using pre-ranked GSEA and single-sample GSEA (ssGSEA) on transcriptomics data derived from human samples.

## Background

Olfactory receptors (ORs) constitute the largest family of seven-transmembrane G-protein-coupled receptors (GPCRs) in the human genome, comprising approximately 900 genes, of which only about 400 are protein-coding and the remainder are non-functional pseudogenes (1). Sequence-based classification organizes human ORs into 18 families (sharing at least 40% amino acid identity) and roughly 300 subfamilies (sharing more than 60% identity) (2). Evolutionarily, these families split into two distinct classes: Class I receptors (families 51, 52, 55, and 56), which are ancient, fish-like receptors generally tuned to water-soluble ligands, and Class II receptors (families 1– 14), which expanded during terrestrial adaptation to detect volatile airborne odorants (3, 4, 5). Comparative analyses across mammals indicate that this repertoire has been shaped by extensive gene gains and losses linked to ecological niche, for example the expansion of OR families 5, 8, and 9 in association with herbivory (6), while analyses of the human genome show that OR families differ in evolutionary rate and mode of gene duplication (7). More recently, Driver et al. (2026) reported extensive gene conversion within the avian-specific gamma-c OR subfamily, alongside evidence of functional diversification and ligand-specific responses among avian ORs (8). Together, these findings highlight the evolutionary and functional diversity of OR genes and suggest that analyzing them as a single homogeneous group may overlook biologically relevant differences among receptor families and subgroups.

In the canonical olfactory pathway, odorant binding activates a conserved adenylyl cyclase III–cAMP signaling cascade within olfactory sensory neurons. Because each mature sensory neuron typically expresses only a single functional OR allele, individual OR transcripts often exhibit low abundance in bulk RNA-sequencing data, making coordinated pathway- or family-level enrichment approaches particularly advantageous. Beyond the olfactory epithelium, OR transcripts have been detected in numerous non-olfactory tissues, with the highest levels outside the olfactory epithelium reported in testis (9), and ectopic ORs have been linked to diverse physiological functions (10), including glucose metabolism mediated by the mouse receptor Olfr734 (11).

Furthermore, declines in olfactory function are closely linked to aging, respiratory infections such as COVID-19, and neurodegenerative disorders. These observations raise the possibility that disease-associated changes in olfactory biology may involve individual OR genes as well as broader family-level expression patterns (12).

Testing family-level hypotheses in transcriptomic datasets remains challenging because standard enrichment resources—such as the KEGG Olfactory Transduction pathway (hsa04740) and the Reactome Olfactory Signaling Pathway (R-HSA-381753)—aggregate nearly all OR genes into a single, undifferentiated gene set based on their shared downstream signaling. This aggregation masks potential family-specific expression dynamics, while inconsistent handling of the large proportion of OR pseudogenes can introduce analytical noise. To address these limitations, we constructed curated, Gene Set Enrichment Analysis (GSEA)-compatible gene set libraries (.gmt files) categorized into the 18 human OR families using annotations from the Human Olfactory Data Explorer (HORDE) database (13) (https://genome.weizmann.ac.il/horde/). We generated three filtering tiers, a complete set, a set excluding annotated pseudogenes, and a stringent set excluding predicted non-functional genes, and validated their technical performance using pre-ranked GSEA and single-sample GSEA (ssGSEA) across human olfactory epithelium and reference tissue transcriptomes. Finally, we provide an openly accessible, re-runnable computational pipeline to facilitate community reuse and future annotation updates.

### Construction and content

All of the data were processed in Google Colab environment using Python 3. Libraries Pandas (v. 2.2.3 ) and Numpy (v. 2.1.3) were used for the data processing. All files and data mentioned available online are deposited on a GitHub (https://github.com/MitoLab-JLF/OR-GSEA) and zenodo (https://doi.org/10.5281/zenodo.24933164) repository, along with the brief usage guide, how to use the resulting .*gmt* files and example of usage, in repository README.

### Sourcing and processing of human OR data

Data were downloaded from The Human Olfactory Data Explorer (HORDE) in comma-separated values format (https://genome.weizmann.ac.il/horde/app/webroot/index.php/; accessed in August 2026) and were further processed using Python 3 in Google Colab environment. The ORs in the file are described by gene symbols. Three separate .*gmt* files for GSEA analysis, where ORs are grouped by families, were created (**Figure S1**). Different filtering stringencies are provided so users can choose an appropriate definition depending on their application. The first file (*HUMAN_OR_families_withPseudo_v01*.*gmt*) includes all OR genes classified by HORDE without any filtering. The second GMT (*HUMAN_OR_families_noPseudo_v01*.*gmt*) file excludes pseudogenes simply identified with the letter *P* at the end of the gene symbols. This criterion was applied only to the final character of the symbol to avoid misclassifying genes belonging to subfamily “P”. The third file (*HUMAN_OR_families_FunctionalOnly_v01*.*gmt*) additionally excludes OR genes with HORDE reported pseudogene probability score greater than 0.3, that describes likelihood of the gene being non-functional. Workflow for each GMT file is available online. Table summarizing number of ORs in each file is in supplementary information file (**Table S1**).

The reliability of HORDE-derived OR gene annotations is supported by an independent annotation effort, which found 92.3–99.4% sequence-level concordance with HORDE across six benchmark species (14).

### Sourcing and processing of transcriptomics data

Transcriptomics data were sourced from supplementary information of previously published paper (9). Chosen for its comprehensive OR gene coverage from multiple tissues. Prior to analysis genes with the expression values of 0.003 and lower were filtered out for GSEA analysis, but were retained for single-sample GSEA (ssGSEA). Google Colab sheet with the workflow is available online.

### GSEA and ssGSEA analysis

After the initial data cleaning, pre-ranked mean log2 fold-change expression of human olfactory epithelium (four samples in dataset) was used for GSEA analysis using GSEA pre ranked tool v. 4.4.0 (15). For technical validity control, gene sets including pseudogenes (*HUMAN_OR_families_withPseudo_v01*.*gmt*) and gene set with excluded pseudogene based on probability (*HUMAN_OR_families_FunctionalOnly_v01*.*gmt*) were used. The fold-change was calculated against reference specimens, as stated in original publication, from which data were sourced (9). Analysis was run with the 1000 permutations, minimal set size was set to 3 and enrichment statistics set to *classic*.

ssGSEA analysis was carried out on mean normalized expression values of human olfactory epithelium (n=4 samples) and multiple reference specimens (single sample per type), obtained as specified before. Data were log2 transformed prior enrichment analysis and minimum set size was set to 3. Gene set with exclude pseudogenes based on its probability (*HUMAN_OR_families_FunctionalOnly_v01*.*gmt*) was used. Python package gseapy (v. 1.3.1) was employed for the analysis and matplotlib (v. 3.10.0) for data visualization. Interactive notebook with example ssGSEA pipeline is available online.

### Utility and discussion

To test the functionality of the OR family gene sets we utilized GSEA analysis. A pre-ranked (.*rnk*) file containing log2 fold-change expression values of human olfactory epithelium relative to reference specimens was evaluated against gene sets containing either all pseudogenes, or only non-pseudogenes filtered by specified criteria. Two separate pre-ranked files were generated for this comparison: the first included the complete background of all detected expressed genes, whereas the second was restricted exclusively to detected OR genes, including pseudogenes. Only genes satisfying the minimal count criteria specified in *Methods* section were retained. Positive normalized enrichment score (NES) corresponds to higher enrichment in olfactory epithelium and negative NES lower enrichment.

Complete background against gene sets containing pseudogenes reached statistical significance (*q*-value < 0.05) for all the OR families (**Table 1**). Two gene sets were rejected from analysis by software, since they did not reach minimum set size criteria.

**Table 1.**
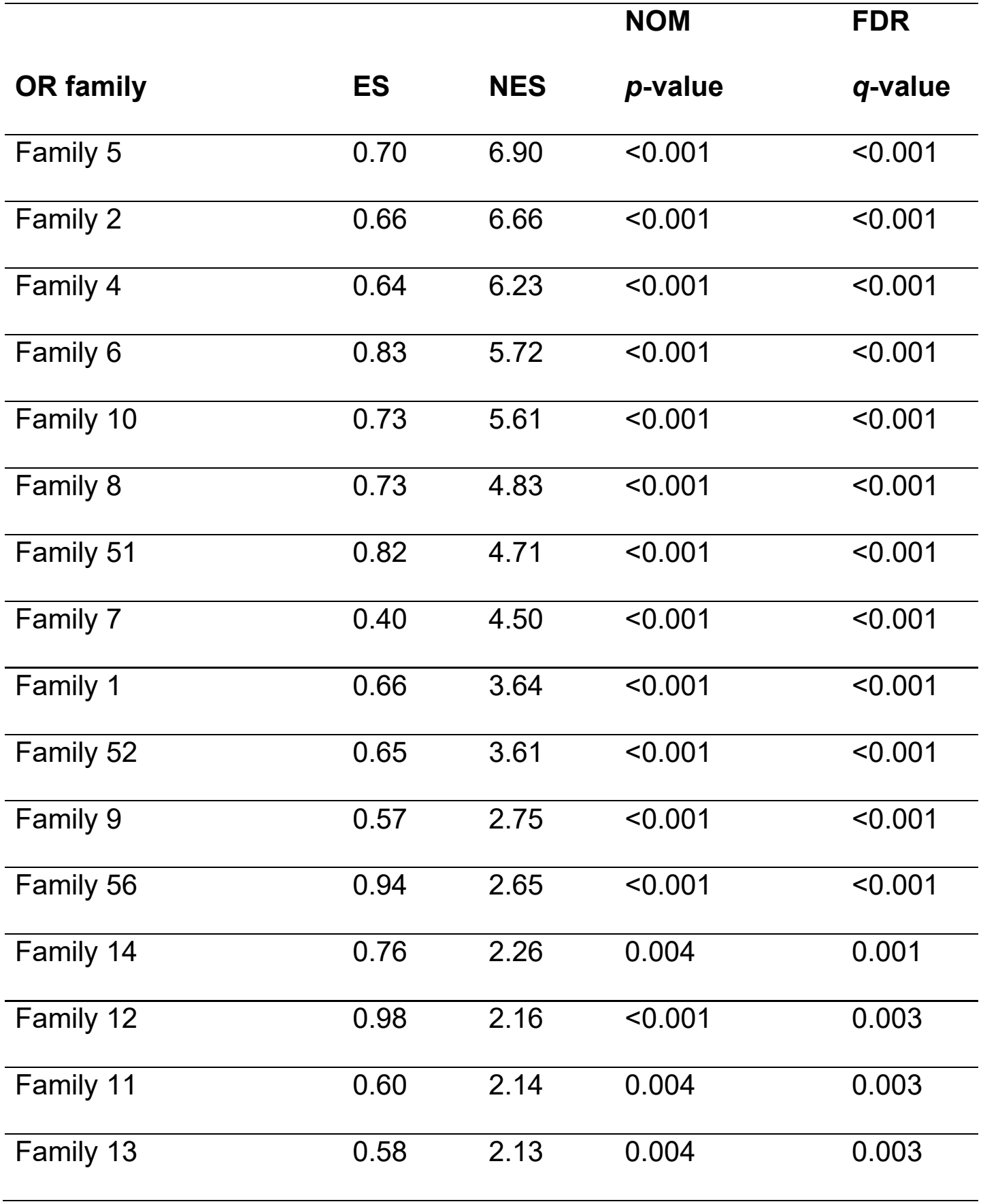
Olfactory receptor (OR) family gene sets enrichment analysis (GSEA) results depicted as enrichment score (ES) and normalized enrichment score (NES) with corresponding nominal (NOM) *p*-values and False Discovery Rate (FDR) *q*-values for specific OR families. GSEA analysis was evaluated using pre-ranked file containing complete background of all detected expressed genes against gene sets containing pseudo and non-pseudo OR genes (*HUMAN_OR_families_withPseudo_v01*.*gmt*). Data were obtained using GSEA pre-ranked tool v. 4.4.0.

When enrichment analysis was restricted to OR genes and the more stringent gene set excluding confirmed and predicted pseudogenes was applied, the mean NES decreased from 4.16 ± 1.71 to 1.47 ± 1.04, and several families no longer maintained statistically significant enrichment (FDR < 0.05) (**Table 2**). These differences reflect the combined effects of changing the background gene universe and applying more stringent pseudogene filtering; therefore, the individual contribution of each factor cannot be distinguished in this comparison. Nevertheless, the results highlight the importance of considering both background selection and gene set composition when interpreting OR family-level enrichment. Notably, OR Family 13 changed its NES from positive to negative, suggesting that its enrichment relative to the whole transcriptome differs from its enrichment relative to other OR genes.

**Table 2.**
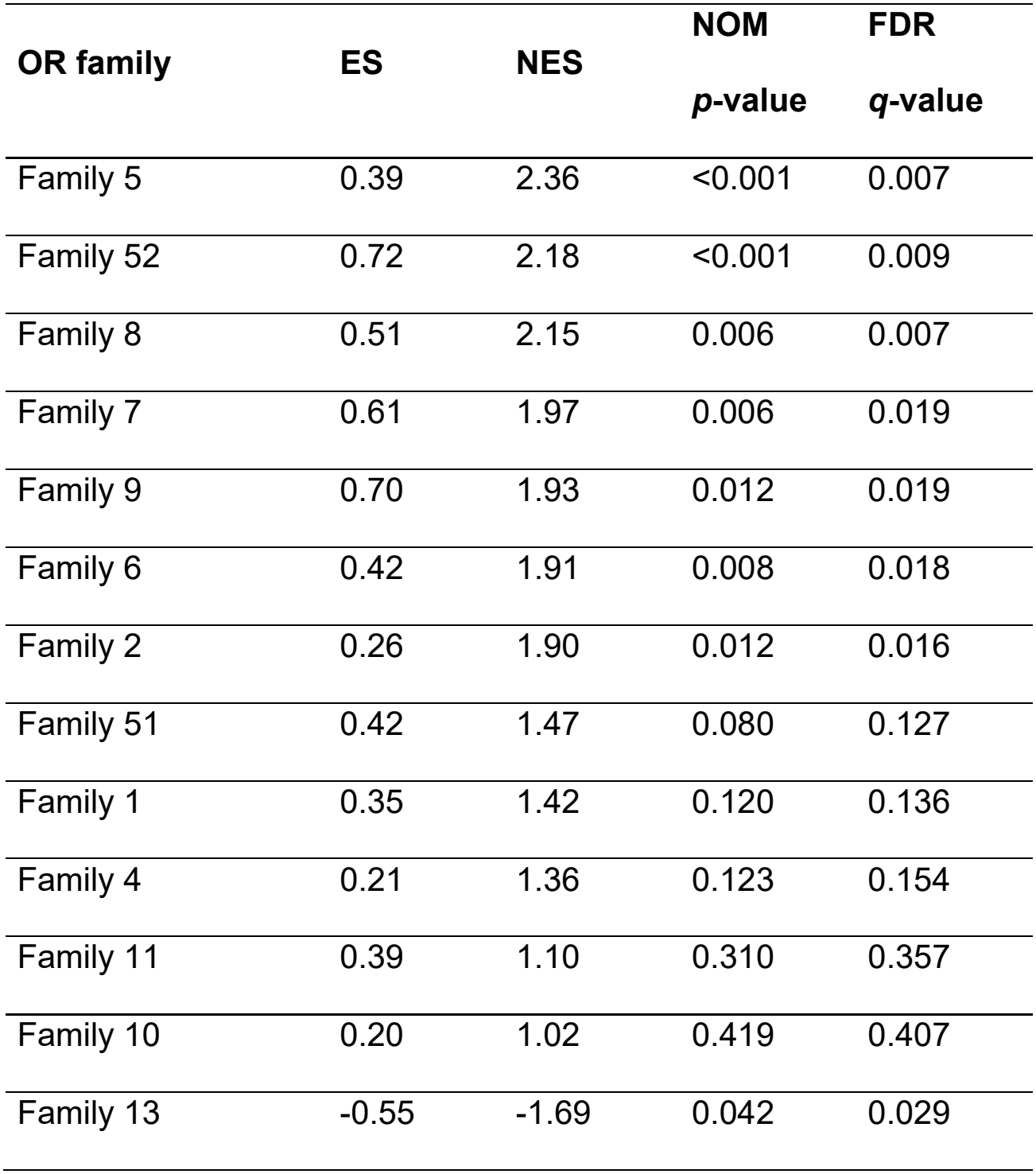
Olfactory receptor (OR) family gene sets enrichment analysis (GSEA) results depicted as enrichment score (ES) and normalized enrichment score (NES) with corresponding nominal (NOM) *p*-values and False Discovery Rate (FDR) *q*-values for specific OR families. GSEA analysis was evaluated using pre-ranked file containing only OR genes against gene sets including only functional OR genes (*HUMAN_OR_families_FunctionalOnly_v01*.*gmt*). Data were obtained using GSEA pre-ranked tool v. 4.4.0.

| **OR family** | **ES** | **NES** | **NOM** ***p*-value** | **FDR** ***q*-value** |
|---|---|---|---|---|
| Family 5 | 0.39 | 2.36 | <0.001 | 0.007 |
| Family 52 | 0.72 | 2.18 | <0.001 | 0.009 |
| Family 8 | 0.51 | 2.15 | 0.006 | 0.007 |
| Family 7 | 0.61 | 1.97 | 0.006 | 0.019 |
| Family 9 | 0.70 | 1.93 | 0.012 | 0.019 |
| Family 6 | 0.42 | 1.91 | 0.008 | 0.018 |
| Family 2 | 0.26 | 1.90 | 0.012 | 0.016 |
| Family 51 | 0.42 | 1.47 | 0.080 | 0.127 |
| Family 1 | 0.35 | 1.42 | 0.120 | 0.136 |
| Family 4 | 0.21 | 1.36 | 0.123 | 0.154 |
| Family 11 | 0.39 | 1.10 | 0.310 | 0.357 |
| Family 10 | 0.20 | 1.02 | 0.419 | 0.407 |
| Family 13 | -0.55 | -1.69 | 0.042 | 0.029 |

To further test for tissue specificity, single-sample Gene Set Enrichment Analysis (ssGSEA) was performed on the log_2_-transformed expression values of human olfactory epithelium alongside various reference tissue specimens. The most stringent set, excluding confirmed and potential pseudogenes, was evaluated against full background of the detected genes. Final enrichment scores are presented in the form of heatmap for across samples (**Figure 1**). Olfactory epithelium exhibited the strongest normalized enrichment score for most of the OR families, and could be considered positive control, since we would expect the highest expression here. It is important to note that skeletal and white blood specimens also exhibited high enrichment of OR family genes. Although we must be cautious with the interpretation, since the NES reflects relative abundance of OR family within a sample. Moreover, while Olender et al. (2016) reported high absolute OR expression in the testis, we observed low ssGSEA scores here. This discrepancy probably arises from the testis’s transcriptional profile, which drops OR genes lower down the ranking within the sample despite their high overall abundance.

**Figure 1.**
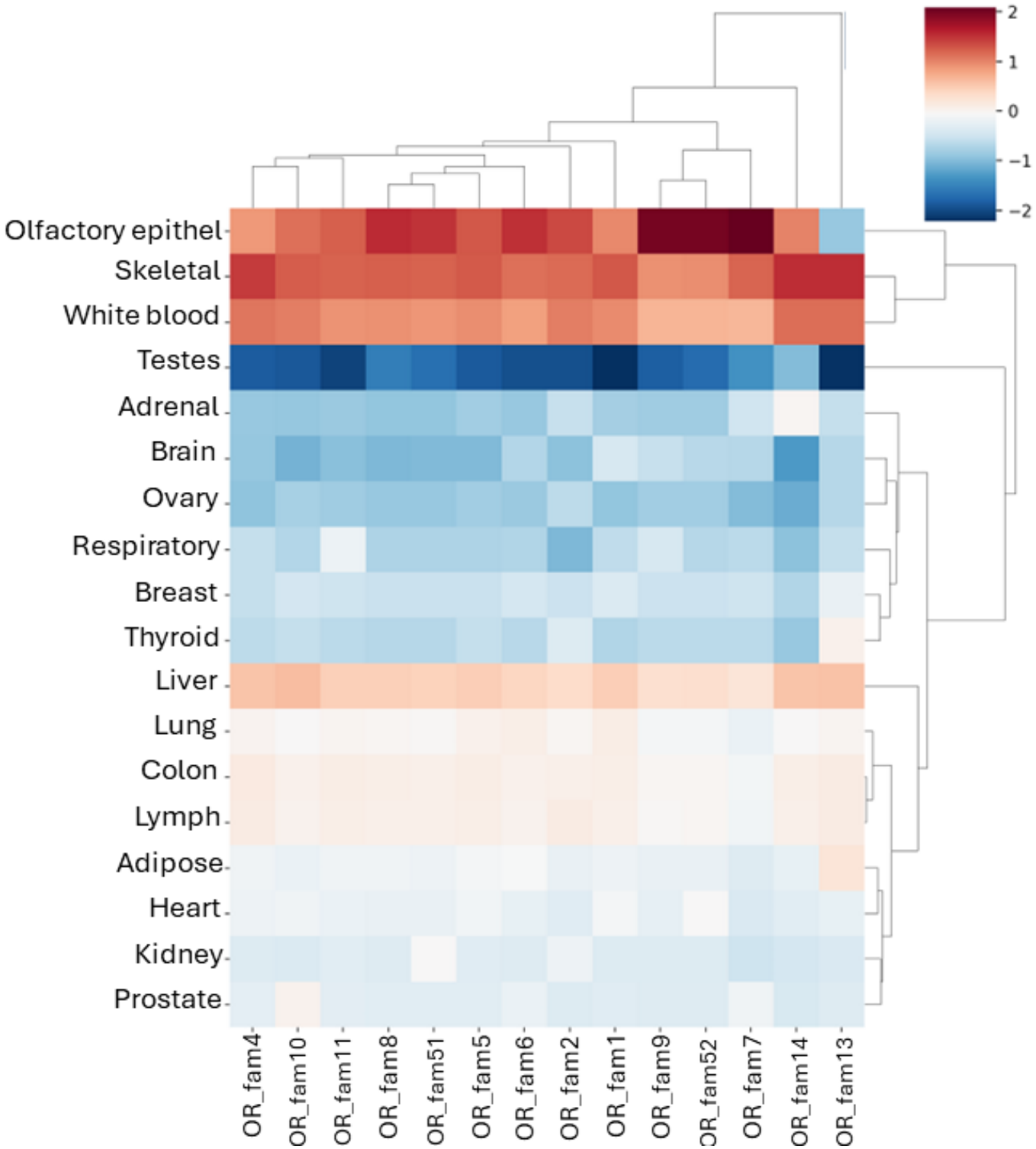
Heatmap depicting normalized enrichment score of expression matrix for various specimens. Color gradient represents relative abundance of individual olfactory receptor families within sample against the full gene background. Red color represents high normalized enrichment score and blue low.

There are as well some limitations to the gene sets. Construction of the presented gene sets is based on HORDE database, which may undergo updates and the sets in its current form may not capture current state. This issue although face all of the sets for GSEA, but it needs to be considered. As the science advances new classification of OR families may emerge or new receptors could be discovered. This information may not be included in HORDE database and manual curation of publications or other databases may be needed to update the gene sets.

A further technical constraint is that several OR families consist of very few member genes. For instance, Family 3 has only six genes in total, which drops to just three when the pseudogenes are excluded. Other families where number of OR genes could fall below ten are Families 9, 11, 12, 14, 55 and 56 (**Table S1**). The enrichment results interpretation of these Families should be careful since it could lead to false positive signals or statistical artefacts. Also, GSEA permutations assume independence among genes, which may not hold for genomically clustered OR genes of one family. Despite this constrains, this study provides transparent and reproducible core idea of OR families gene sets construction and utilize its technical functionality for enrichment analysis.

## Conclusion

Our work provides ready to use gene sets for GSEA or ssGSEA along with the testable hypothesis regarding the distinct biological roles of individual human OR families. Three gene sets were created, where one consists of all OR genes including pseudogenes and the other two contains only functional genes filtered based on defined criteria. Part of the gene sets is reproducible pipeline with the specific examples available in the online repository. Technical validation across human transcriptomic datasets confirms the utility of these libraries while demonstrating that enrichment results are sensitive to background gene selection and pseudogene filtering. This resource brings a transparent and reproducible framework for family-level OR enrichment analysis.

## Declarations

### Ethics approval and consent to participate

Not applicable

### Consent for publication

Not applicable

### Availability of data and materials

The OR genes were sourced from HORDE database [https://genome.weizmann.ac.il/horde/app/webroot/index.php/]. Original analyzed data were sourced from Olender et al. (9) and processed data are available on zenodo [https://doi.org/10.5281/zenodo.24933164] and github [https://github.com/MitoLab-JLF/OR-GSEA] along with the workflows in jupyter notebooks.

### Authors’ contributions

JŠ: Conceptualization, Methodology, Software, Data curation, Formal analysis, Visualization, Writing – original draft.

NH: Validation, Investigation, Writing – review and editing.

MK: Supervision, Conceptualization, Project administration, Funding acquisition, Writing – original draft.

All authors read and approved the final manuscript.

## Acknowledgements

Claude 5.5 Sonet (Anthropic) was used for the check of the python code and readability improvement. The authors reviewed all suggestions and take full responsibility for the content.

