## Supplementary information for "OR-GSEA: Curated family-level gene sets for human olfactory receptors"

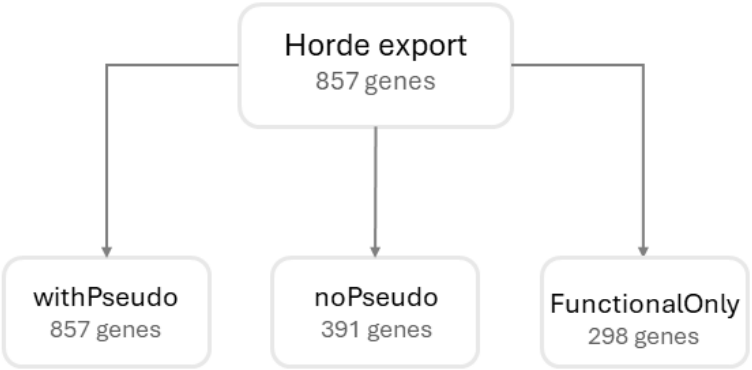


**Figure S1.** Scheme of olfactory receptor genes filtering of HORDE export according to defined conditions. Where *withPseudo* represents gene set with all OR genes; *noPseudo*, gene set with pseudogenes filtered out; *FunctionalOnly* is gene set with additional pseudogenes filtration based on probability.

**Table S1.** Number of olfactory receptor (OR) genes for each family in different *.GMT* files. File1: *human_OR_families_withPseudo_v01.gmt* - with pseudogenes; File2: *human_OR_families_noPseudo_v01.gmt* – without pseudogenes; File3 *HUMAN_OR_families_FunctionalOnly_v01.gmt* – without pseudogenes and potential pseudogenes.

| OR Family | File 1 | File 2 | File 3 |
| --- | --- | --- | --- |
| Family 1 | 39 | 28 | 22 |
| Family 2 | 113 | 68 | 56 |
| Family 3 | 6 | 4 | 3 |
| Family 4 | 127 | 51 | 35 |
| Family 5 | 112 | 47 | 38 |
| Family 6 | 51 | 30 | 19 |
| Family 7 | 113 | 11 | 11 |
| Family 8 | 48 | 24 | 19 |
| Family 9 | 23 | 9 | 6 |
| Family 10 | 65 | 36 | 29 |
| Family 11 | 25 | 8 | 8 |
| Family 12 | 3 | 2 | 1 |
| Family 13 | 22 | 12 | 9 |
| Family 14 | 7 | 6 | 3 |
| Family 51 | 44 | 23 | 18 |
| Family 52 | 49 | 26 | 19 |
| Family 55 | 1 | 0 | 0 |
| Family 56 | 9 | 6 | 2 |
